# Intratumoral microdialysis sampling of abemaciclib in young adults with high-grade glioma

**DOI:** 10.64898/2026.12.12.773561

**Authors:** Margaret Fagan, Jennifer Derise, John Heiss, Desmond Brown, John Glod, Dima A. Hammoud, Yuanyuan Jiang, Jing Li, Trung Pham, Cody Peer, Rachel Ashe, Tryston T. Metz, Keith T. Schmidt, William D. Figg, Stephen M. Hewitt, Brigitte C. Widemann, Sadhana Jackson

**Affiliations:** Pediatric Oncology Branch, National Cancer Institute (NCI), NIH, Bethesda, MD 20892, United States of America; Surgical Neurology Branch, National Institute of Neurological Disorders and Stroke (NINDS), NIH, Bethesda, MD 20892, United States of America; Radiology and Imaging Sciences, Clinical Center, NIH, Bethesda, MD 20892, United States of America; Karmanos Cancer Institute, Wayne State University School of Medicine, Detroit, MI 48201, United States of America; Clinical Pharmacology Program, National Cancer Institute (NCI), NIH, Bethesda, MD 20892, United States of America; Experimental Pathology Lab, National Cancer Institute (NCI), NIH, Bethesda, MD 20892, United States of America

**Keywords:** Abemaciclib, Microdialysis, Diffuse midline glioma, High-grade glioma, Blood–brain barrier

## Abstract

**Background:** Abemaciclib is an FDA-approved cyclin-dependent kinase 4/6 inhibitor that impairs tumor growth, including malignant gliomas. The aim of this study was to evaluate tumor abemaciclib concentrations in adult-type diffuse gliomas and pediatric-type diffuse high-grade gliomas and link these findings to opportunities of future use.

**Methods:** Patients with progressive gliomas, including diffuse midline glioma (DMGs) were deemed eligible for participation. After 4.5 days of abemaciclib, patients underwent surgical resection or biopsy then microdialysis catheter placement. Abemaciclib levels in plasma, brain tissue and dialysate were measured by LC-MS/MS. Findings of intratumoral abemaciclib concentrations >10 nM warranted abemaciclib (daily) restart with temozolomide (daily x 5 days) in 28-day cycles.

**Results:** Between October 2022 and January 2026, four patients, mean age 27 years (range 22-35), were enrolled in the study; including two with disease involving the midline. Grade 3 lymphopenia and anemia were noted. No patients experienced drug or surgery attributed > grade 3 adverse events. The brain tissue total and unbound concentrations ranged between 286.0-3387.8 and 10.6-38.3 nM, respectively; with a unbound drug brain-to-plasma partition ratio (Kp,uu) range of 1.17-4.96. We also found that brain dialysate AUCs ranged from 347.29-866.0 hr*nM, resulting in Kp,uu ranges of 0.25-1.61. Three participants met criteria for maintenance abemaciclib/temozolomide. The average duration of maintenance therapy was 5 cycles (range 3-7 cycles).

**Conclusion:** Intratumoral microdialysis sampling of gliomas was safe and feasible. Abemaciclib penetrated both cortical and midline regions. Future diffuse midline glioma studies would benefit from intratumoral pharmacology sampling, to better understand treatment disease response.

**Key Points:**

- Poor understanding of drug permeability to high grade gliomas limits predicting therapy responses
- Real-time evaluations of brain intratumoral abemaciclib concentrations through biopsy or microdialysis along with clinical exams, serve as an opportunity to link pharmacokinetics to drug toleration and treatment side effects

**Importance of Study:** This study explored findings of biopsy and microdialysate sampling for abemaciclib in malignant gliomas, including diffuse midline glioma. These findings helped to determine the CNS exposure of this agent reaching its predicted target to then observe long-term treatment effects. Future neuro-oncologic studies warrant real-time pharmacologic sampling along with clinical and radiologic assessments to optimize therapeutic options.

## Introduction

High grade gliomas (HGG), including diffuse midline gliomas (DMG) are characterized by their highly aggressive tumor growth and treatment resistance. These infiltrative tumors can harbor alterations and mutations (E.g. H3K27M), making treatment quite difficult.^1^ Specifically for DMGs, many agents have been unsuccessful in prolonging survival, therefore ongoing studies are focused on linking the tumor’s molecular signature to targeted therapies.^2,3^

One of the many challenges to providing disease-directed therapy for HGGs is related to the amount of drug delivery to the tumor. Intra-tumoral heterogeneity is typical, with higher blood-brain barrier/blood-tumor barrier (BBB/BTB) permeability noted within the tumor core and lower permeability, within the peritumoral and distant brain regions; especially for cytotoxic or cytostatic therapies.^4–7^ Additionally, measurement of CNS drug entry and treatment response markers has been mainly limited to surgical tissue sampling, cerebrospinal fluid evaluations, or ventricular fluid drain collections.^8–11^ Yet, in the case of DMG, which are rarely resectable, drug permeability and intratumoral response markers throughout the midline of the brain and tumor are poorly understood.^12,13^ A paucity of knowledge related to tumor directed treatment exposure over time has hindered advancements in a disease with a median overall survival of 13 months.^14^

Intratumoral biopsies for drug pharmacology studies, in both the cortical and diffuse midline gliomas, have been used to determine if tumor drug concentrations were therapeutic. Yet, biopsies only provided a one-time drug concentration measurement, without providing further data on drug exposure over time within the brain tumor.^2,12,15,16^ In contrast, the use of intracerebral microdialysis, within CNS tumoral and/or peritumoral tissue, to collect extracellular fluid, has been used infrequently in the brain tumor setting and allows for longitudinal drug concentration sampling.^17–22^ Specifically, Portnow et. al. has long detailed the successful use of this tool for neuropharmacokinetics, so as to document real-time measurements of cytokines, chemotherapy, and/or metabolites over short durations in adult patients with primary malignant gliomas or brain metastases.^22–27^

Abemaciclib is an FDA-approved agent for metastatic breast cancer that has previously been shown to have high CNS penetration to the cortex and cerebrospinal fluid in patients and preclinical models.^28–30^ Specifically, Rahman et al. detailed positive preliminary findings of abemaciclib given after radiation therapy in newly diagnosed glioblastoma patients, in which their group reported prolonged progression-free survival (NCT02977780; 11/18/26) (Hazard Ratio [HR] 0.72, 95% Confidence Interval [CI] 0.49-1.06). Yet upon reanalysis, abemaciclib was not found to provide a survival advantage (HR 1.00, 95% CI, 0.75 to 1.34).^31,32^ Additionally, other CDK4/6 inhibitors, ribociclib and palbociclib, have shown both preclinical and clinical efficacy in DMG and glioblastoma, with noted increased tumor necrosis.^33–38^ These collective findings further demonstrate the need to detail abemaciclib’s penetration within the midline brain structures, particularly within the context of the adult-type diffuse glioma and pediatric-type diffuse high-grade glioma microenvironment.

In this phase 0/1 study, we explored cortical and midline glioma extracellular fluid versus plasma concentrations of abemaciclib for safety and tolerability in young adults. Our study objectives were to 1) evaluate safety and feasibility of intratumoral microdialysis placement post high grade glioma resection or midline glioma biopsy, 2) evaluate safety and feasibility of brain interstitial dialysate sampling in glioma participants post abemaciclib administration, and 3) measure intratumoral vs. systemic concentrations of abemaciclib in glioma participants post abemaciclib administration. This small study provided proof of principle in sampling cortical vs. brainstem extracellular fluid longitudinally. In patients with intratumoral concentrations above a therapeutic threshold, we aimed to examine abemaciclib in combination with temozolomide for prolonged treatment in the recurrent/progressive disease setting. Our findings suggest that measurement of tumor concentrations of agents may provide important and individualized information on treatment response in both adults and children with high grade glioma.

## Methods

### Study subjects

This NCI Cancer Therapy Evaluation Program (CTEP) sponsored study was approved by the Institutional Review Boards at the National Institutes of Health, and all patients were provided informed consent for participation. Eligible patients were 18-39 years old with a diagnosis of recurrent adult-type diffuse gliomas or pediatric-type diffuse high-grade gliomas, including DMG, defined by pathologic staining or MRI findings, respectively. All patients had a clinically indicated need and were deemed safe for surgical intervention with a resection (cortical tumors) or biopsy (midline tumors). Patients were required to have: Karnofsky performance status (KPS) of ≥ 50%; normal liver and kidney function; absolute neutrophil count (ANC) ≥ 1500 cells/mm^3^; and a platelet count ≥ 100,000 cells/mm^3^. Patients were excluded if they were currently receiving chemotherapy or radiation therapy, allergic to abemaciclib, temozolomide, pregnant or breast-feeding, had a serious medical or psychiatric illness, or a social situation that could interfere with catheter placement/monitoring. A washout period of at least 14 days or 4 half-lives from last disease directed therapy, whichever was shorter, was required between last chemotherapy dose and treatment. NCI common terminology criteria for adverse events (CTCAE v5) that were grade 3 or greater baseline neurologic symptoms, were excluded from study participation.

### Sex as a biological variable

All sexes were encouraged to participate in the clinical trial. Both male and female sexes were enrolled in NCT05413304 (registration 06/09/22), yet with such a small population, these findings may not fully represent sex as a biological variable.

### Study approval

This study was approved by the National Institutes of Health Institutional Review Board. Written informed consent was received prior to participation.

### Study design

Abemaciclib was supplied by CTEP, DCTD, NCI; provided to the NCI under a Collaborative Agreement (CRADA) between Eli Lilly and the NCI Division of Cancer Treatment and Diagnosis. For 4.5 days, participants were administered abemaciclib 200mg by mouth twice daily with up to 8 ounces of water. On the 5^th^ day of administration, participants took their last dose prior to the surgical intervention with a sip of water. If patients met criteria to start maintenance treatment, schedule was as follows: Abemaciclib 100mg po BID x 28 days with Temozolomide 150mg/m^2^ po daily x 5 days for cycle 1 and then Abemaciclib 100mg po BID x 28 days with Temozolomide 200mg/m^2^ for subsequent cycles.

Following surgical resection or biopsy (intra-operative pathology confirmed), one MDialysis 70 Microdialysis Brain Catheter (ref no. P00049, MDialysis, Sweden) was placed into tumoral or peritumoral tissue (within 5 mm from the resection/biopsy area, outside of the immediate surgical cavity). CT imaging performed within 1 hour post-operatively confirmed catheter placement by identification of the radio-opaque gold tip. After transfer to the intensive critical care unit, the catheter inlet tubing was connected to a portable syringe pump (ref no. P000127, MDialysis, Sweden) containing CNS Perfusion Fluid (ref no. P000151, MDialysis, Sweden). Dialysis fluid was circulated at a rate of 0.5 µl/min with continuous collection of dialysate samples. The collection vials were changed at timed intervals.

While inpatient, each patient was closely monitored for neurologic symptoms while the catheter was in place. Pre-abemaciclib blood samples were collected up to 15 minutes prior to abemaciclib administration, at the time of last dose pre-surgery and: 1, 2, 4, 6, 8, 10, 24, 26, 30, 34, 38, 40, 44, 48, and 72 hours after catheter insertion (5 ml per collection). Blood samples were collected in heparinized syringes, promptly mixed by inversion, and then placed on wet ice until centrifuged at 1300×g for 10 min at 4°C. Plasma supernatant was then stored frozen at −80°C or below, until subsequent batch analysis via liquid chromatography-tandem mass spectrometry (LC–MS/MS). Dialysate samples were collected continuously using microvials after the portable syringe pump connection on post-operative day 0. Microvials were changed 2, 6, 10, 14, 18, 22, 26, 30, 34, 38, 40, 44, and 48 hours after catheter insertion. Microvials containing dialysate samples were stored on dry ice until all samples were collected. Thereafter, the dialysate samples were stored at or below −80°C until LC–MS/MS analysis.

### *In vitro* microdialysis recovery

The 70 Microdialysis Brain Catheter with a polyarylethersulphone membrane, molecular weight cut-off of 20 kDa, and inlet/outlet tubing diameter of 1 mm was used. Before the recovery experiment, the probe was perfused with the drug-free CNS Perfusion Fluid (ref no. P000151, MDialysis, Sweden) at a flow rate of 0.5 µL/min using a precision microinfusion pump CMA 402 (CMA Microdialysis AB, MDialysis, Sweden) for 1 hour to enable equilibrium. Then, the probe was fully immersed in the CNS Perfusion Fluid containing 50 nM abemaciclib, under magnetic stirring to mimic *in vivo* conditions, and the probe was perfused with the drug-free CNS Perfusion Fluid at a flow rate of 0.5 µL/min. The dialysate was collected for 2 h using a CMA 470 refrigerated fraction collector (temperature set at 4°C). Three independent experiments were performed with 3 different probes.

Abemaciclib concentrations in the pre-dialysis and dialysate samples were determined by liquid chromatography coupled with tandem mass spectrometry. The *in vitro* recovery was calculated using (Eq. 1)

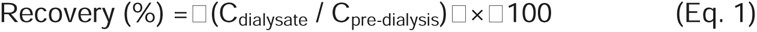

Where C_dialysate_ is the mean abemaciclib concentration in the dialysate; C_pre-dialysis_ is the original drug concentration (50 nM) in the pre-dialysis solution.

### Analytical method to evaluate abemaciclib concentrations

Plasma concentrations of abemaciclib were determined using a solid-phase extraction (SPE) technique. Briefly, 100 µL of plasma calibrators, quality controls, and samples were added to 200 µL of a 1 ng/mL aqueous solution of d8-abemaciclib as the internal standard, IS (Clearsynth, San Diego, CA). After the mixture was mixed by vortex, the mixture was spun down in a centrifuge at 17000 g for 30 minutes. Afterwards, 250 µL of the supernatant was added to an Evolute Express ABN SPE cartridge (Biotage, Salem, NH). The contents within the SPE cartridge were pushed through using a positive pressure manifold, followed by a wash of 5% acetonitrile in water to remove unwanted endogenous materials. Abemaciclib and IS were eluted from the cartridge by washing with acetonitrile. The contents were then dried down under nitrogen and reconstituted in 75 µL of 40:60 methanol:10 mM aqueous ammonium bicarbonate buffer. Everything was mixed by vortex and stored in the autosampler at 6°C for LC–MS/MS analysis.

Microdialysis fluid abemaciclib concentrations were determined using a standard dilution technique. A 20 mM mesylate solution in normal saline was used as a surrogate matrix for dialysate calibrators and quality controls. For calibrators and quality controls, 20 µL were used. For samples, 5 µL were diluted into 15 µL of surrogate matrix for a total volume of 20 µL. Once calibrators, quality controls, and samples were added to the collection plate, 60 µL of 10 ng/mL IS in a 53:47 methanol:1 mM ammonium bicarbonate, 1.3 mM mesylate aqueous solution was added to each. Everything was mixed by vortex and stored in the autosampler at 6°C for LC–MS/MS analysis.

Brain tissue abemaciclib concentrations were determined using a similar method to plasma samples. Mouse brain tissue homogenate was used as a surrogate matrix for calibrators and quality controls and was prepared by homogenizing tissue in water at a concentration of 100 mg tissue/mL of water. Briefly, 50 uL of homogenized calibrators, quality controls, and samples were mixed with 200 µL of 0.1% formic acid in acetonitrile and added to an Evolute Express ABN SPE cartridge (Biotage, Salem, NH). Contents were pushed through the cartridge using a positive pressure manifold, followed by a wash of 5% acetonitrile in water, and finally a wash of acetonitrile. The contents were then dried down under nitrogen and reconstituted to 100 µL with 40:60 methanol:10 mM aqueous ammonium bicarbonate buffer. Everything was mixed by vortex and stored in the autosampler at 6°C for LC–MS/MS analysis. Unbound fraction of abemaciclib in plasma and tumor tissue were determined using equilibrium dialysis, as described previously.^39,40^ Unbound concentrations were calculated as total concentration x unbound fraction. The unbound fraction of abemaciclib (shown as mean) in patient plasma (matrix) or tumor (matrix) samples were measured to be 0.050 ± 0.024 and 0.015 ± 0.050, respectively (Supp. Data File 1).

Liquid chromatography-tandem mass spectrometry analysis was performed on a Waters TQ-S Micro mass spectrometer (Waters, Milford, MA) coupled with an Acquity UPLC H-class system (Waters, Milford, MA). The LC separation was achieved using an Acquity UPLC CSH C_18_ column (2.1 × 50 mm, 1.7 µm) (Waters, Milford, MA) at 45 °C. The mobile phase solvent A was an aqueous buffer of 10 mM ammonium bicarbonate, pH adjusted to 10.5, and mobile phase solvent B was a mixture of 9:1 methanol:100 mM aqueous buffer. The mobile phase was delivered at a flow rate of 0.5 mL/min. The initial mobile phase composition was 50% solvent A and 50% solvent B, and was maintained for 1 minute. After the first minute, solvent B was increased to 100% over a 2-minute span, after which conditions were held until 4.5 minutes. Over the next 0.5 minutes, the mobile phase composition was returned to 50% solvent B for a total runtime of 5 minutes.

The column eluent was monitored using a Waters Xevo TQ-S Micro mass spectrometer using electrospray ionization operating in positive mode. The mass spectrometer was programmed to monitor the following multiple reaction monitoring (MRM) *m/z* transitions: 507.12 → 393.07 and 515.12 → 393.07 for abemaciclib and IS, respectively. Calibration curves for abemaciclib were computed using the area ratio peak of the analysis to the internal standard by using a quadratic regression with 1/x^2^ weighting for all sample types, with a calibration range of 0.1–500 ng/mL (lower limit of quantitation [LLOQ] = 0.2 nM) for plasma and 2-1000 ng/mL (LLOQ = 4 nM) for microdialysis fluid and brain tissue; lower limit of detection (LLOD) for microdialysate measurements was 0.49 nM. Passing bioanalytical evaluation of quality controls allowed for +/- 15% variability in accuracy and precision, per FDA guidelines. All measurements were performed in a CLIA-accredited laboratory.

### Pharmacokinetic analysis

Pharmacokinetic parameters for abemaciclib were determined using noncompartmental analysis (NCA) (Phoenix^®^ WinNonlin version 8.6, Certara USA Inc., Radnor, PA, USA). Maximum concentration (C_max_) and time to maximum concentration (T_max_) were determined directly from the measured data points. The elimination rate (k_el_) constant derived from the terminal slope of the measured concentrations was calculated for both plasma and microdialysate; half-life (t_1/2_) estimates of plasma abemaciclib concentrations were calculated from k_el_ and reported. Abemaciclib concentrations with brain tumor tissue or brain dialysate >10 nM determined qualification to restart abemaciclib therapy during maintenance cycles. This value was based on IC_50_ of CDK4 being approximately 2 nM, with intent to classify threshold as 5 times greater than IC_50_ of CDK4.^41–43^ Threshold to restart therapy was based on previous studies demonstrating abemaciclib has a higher selectivity for CDK4 inhibition over CDK6.^29^ For both plasma and microdialysate, the area under the concentration-time curve (AUC) from the initial observation (time zero for plasma, 7 to 11 hours post-dose for microdialysate) to the last measurable concentration (AUC_last_) was calculated using the linear up-log down trapezoidal rule. The AUC_inf_ (AUC from the first observation to infinity) in both plasma and microdialysate were calculated via the addition of AUC_last_ and the extrapolation beyond the last measurable concentration (C_last_) determined via dividing C_last_ by k_el_. Plasma AUC_inf_ is reported and used for further derivative calculations. For one subject (Pt 2), 73% of the AUC_inf_ calculation was extrapolated beyond the C_last_ measurement; to limit extrapolation, reported brain dialysate AUC calculations were bound to 0-72 hours post-dose (AUC_0-72h_) and used for further derivative calculations. Table S1 summarizes all AUC calculations for plasma and brain dialysate. The unbound drug brain-to-plasma partition ratio (Kp,uu) was calculated by the ratio of AUC in brain dialysate to unbound drug AUC in plasma. All calculated pharmacokinetic parameters were summarized using descriptive individual-level statistical observations.

### Clinical and radiographic evaluations

This study was monitored by the Clinical Trials Monitoring Service (CTMS). Data was submitted to CTMS at least once every two weeks via Medidata Rave, with on-site audits conducted three times annually. Data from Medidata Rave and CTEP-AERS was reviewed by the CTMS on an ongoing basis as data were received. Baseline clinical labs of CBC with differential, CMP, urinalysis, and HCG were obtained prior to abemaciclib and repeated monthly during maintenance therapy. CTCAE version 5.0 was utilized for adverse event reporting. Any grade 3 or higher toxicity that was deemed attributable to abemaciclib within the first 4.5 days required drug discontinuation and subject removal from the study. If grade 3 or higher toxicity was noted during maintenance therapy (abemaciclib combined with temozolomide), then both therapies were held until symptoms resolved to grade 1-2. Per protocol, patients were imaged less than or equal to every 3 months. If suspected change was noted in clinical exam or brain MR, imaging was obtained every 4-6 weeks. Brain radiographic evaluations were conducted along with a monthly physical exam by the home oncologist/clinical teams. The Response Assessment in Neuro-Oncology (RANO) 2.0 criteria were used for the determination of stable disease, progression, partial, or complete response.^44,45^

### Immunohistochemical studies

Post-treatment biopsy tissue samples were forwarded to the Laboratory of Pathology for standard-of-care diagnostic review. The formalin-fixed, paraffin embedded specimens were sectioned at 5um, and stained for Ki-67 with the mouse monoclonal antibody (clone MIB1) on a Roche BenchMark ULTRA PLUS instrument in the CLIA Laboratory. Staining was interpreted as percent of positive tumor cell nuclei stained by direct observation, with H&E co-review.

## Results

Five patients were consented to the study from October 2022 to January 2026 (NCT05413304) (Fig. 1).^46^ Four of the patients were enrolled and deemed evaluable, as one patient demonstrated persistent thrombocytopenia prior to abemaciclib therapy or surgical intervention; precluding participation on study (Tab. 1, Suppl. Tab. 1). All patients underwent surgical debulking or biopsy for their recurrent gliomas (patients 1 and 2) or diffuse hemispheric with midline extension and diffuse midline glioma (patients 3 and 4, respectively). All patients tolerated microdialysis catheter insertion without associated bleeding, infection, pain, or other incidents attributable to foreign material placement. The catheter tip was localized on postoperative MR images by co-registration and volume matching of MRI and CT scans (Fig. 2). Post-operatively, each patient was transferred to and cared for in the critical care unit throughout the microdialysis sampling period.

**Figure 1.**
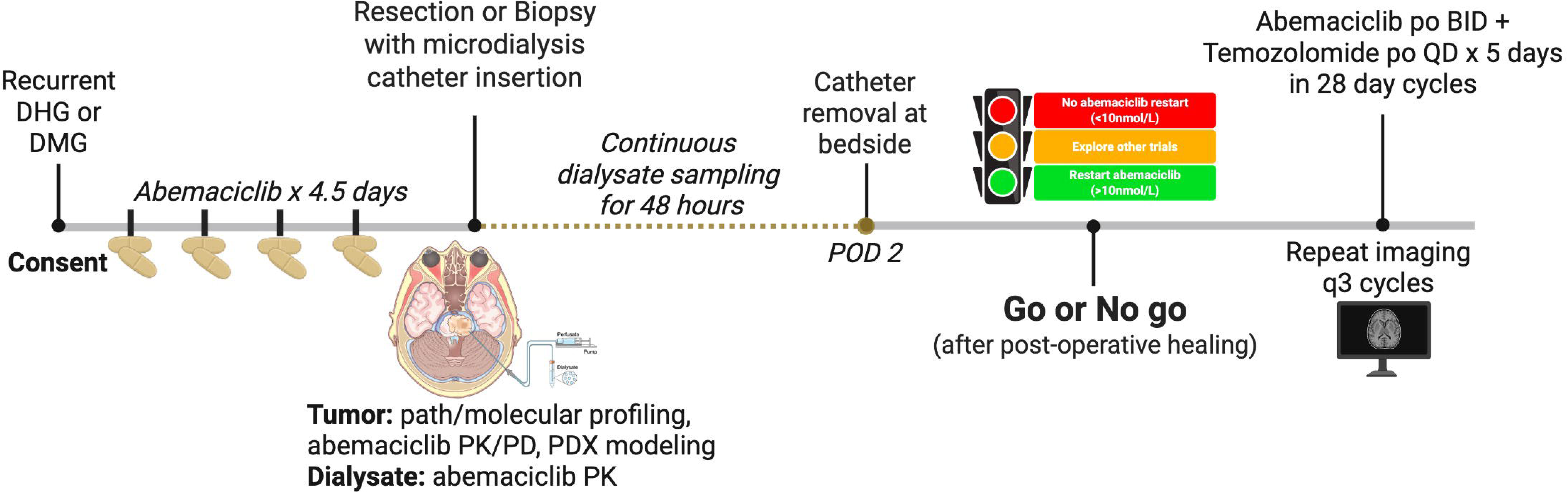
Clinical trial schema.

**Figure 2.**
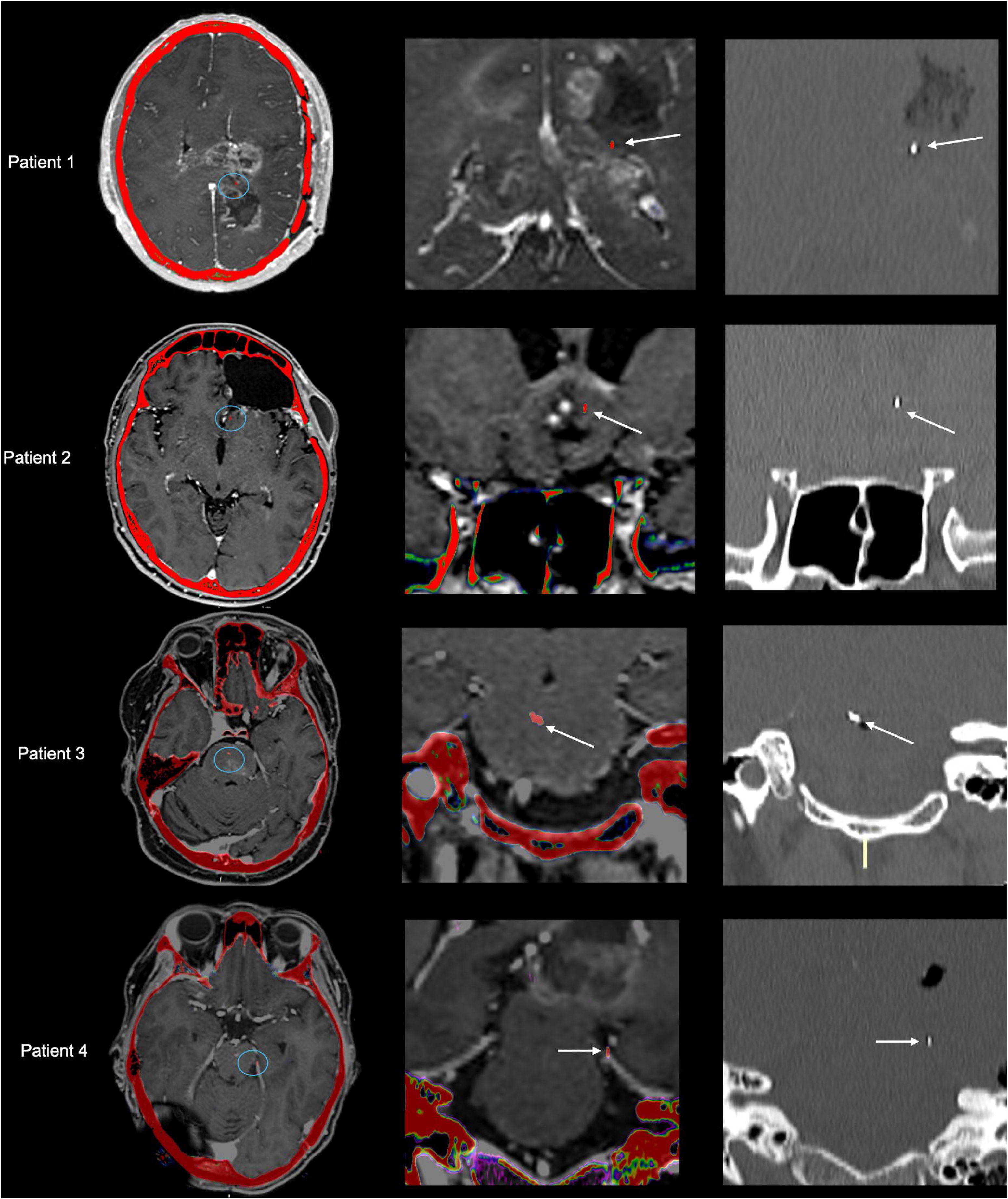
Confirmation of brain microdialysis placement. MRI brain with CT scan (bone windows) co-registered for patients 1-4, demonstrating the catheter tip in both axial and coronal planes with a denoted red pixel (A-D) and surrounding blue triangles demarcation.

**Table 1.** Patient demographics.

| Characteristics | n=4 (%) |
|---|---|
| Median age (range) | 25 (22-35) |
| Biological sex |  |
| Male | 2 (50) |
| Female | 2 (50) |
| Race |  |
| Asian | 1 (25) |
| White | 3 (75) |
| Tumor Type |  |
| Astrocytoma, IDH mutant | 1 (25) |
| Diffuse hemispheric glioma, G34-mutant | 2 (50) |
| Diffuse midline glioma, H3K27-altered | 1 (25) |
| Previous lines of treatment |  |
| 1 | 1 (25) |
| 2 | 2 (50) |
| 3 | 1 (25) |

### Clinical Course

Patient 1 was a 28-year-old female who presented after the first recurrence of diffuse hemispheric glioma, H3 G34-mutant. She tolerated pre-surgical abemaciclib without serious adverse events and underwent surgical debulking of a large left parietal lesion, allowing for three surgical specimens to be acquired for pharmacologic studies. While the immediate post-operative course was unremarkable, on day 11 from surgical debulking, the patient expressed headache pain and demonstrated signs of disease progression with ventriculomegaly on clinical imaging, requiring ventriculoperitoneal shunt placement. Despite initiation of steroids and surgical intervention, continued tumor growth precluded the restart of abemaciclib and the patient/family elected to transition to hospice care. Pharmacology studies of brain tumor tissue, and dialysate each demonstrated abemaciclib levels greater than 10 nM (Table 2), which qualified candidacy for re-initiation of abemaciclib with temozolomide therapy.

**Table 2.** Pharmacokinetic parameters of total and unbound abemaciclib in plasma and brain.

|  | Plasma total drug |  |  | Plasma unbound drug<sup>a</sup> |  | Brain dialysate |  |  | Brain tissue sampling time<sup>‡</sup> | Brain tissue total drug | Brain tissue unbound drug |  |  |  |
|  | Tmax (hr) | Cmax (nM) | AUC<sub>inf</sub> (hr*nM) | Cmax (nM) | AUC<sub>inf</sub> (hr*nM) | Tmax (hr) | Cmax (nM) | AUC<sub>0-72h</sub> (hr*nM) | hr | nM | nM | Kp (brain tissue)<sup>b</sup> | Kp, uu (Dialysis)<sup>c</sup> | Kp, uu (brain tissue)<sup>d</sup> |
|---|---|---|---|---|---|---|---|---|---|---|---|---|---|---|
| 1 | 0.38 | 360.03 | 11947.5 | 21.60 | 716.85 | 13.00 | 24.71 | 347.29 | 6.67 | 3387.77 | 38.33 | 15.06 | 0.48 | 4.96 |
| 2 | 7.02 | 378.19 | 10930.6 | 22.69 | 655.84 | 7.00 | 7.46 | *166.29 | 5.25 | 2202.00 | 26.60 | 9.72 | 0.25 | 3.91 |
| 3 | 8.90 | 287.05 | 8941.0 | 17.22 | 536.46 | 10.90 | 105.78 | *865.96 | 5.32 | 286.0 | 10.60 | 1.59 | 1.61 | 1.33 |
| 4 | 7.20 | 412.17 | 11704.3 | 24.73 | 702.26 | ND | BLQ | ND | 3.35 | 2400.00 | 13.00 | 9.61 | ND | 1.17 |

<sup>a</sup> Unbound abemaciclib plasma exposure (Cmax or AUC) was calculated by the total drug exposure (Cmax or AUC) multiplied by the unbound fraction in human plasma (0.06)<sup>1,2</sup>
<sup>b</sup> Kp is calculated as the ratio of total drug concentration in tumors to that in plasma with time-matched values at tissue sampling.
<sup>c</sup> Kp, uu represented the ratio of AUC<sub>0-72h</sub> in brain dialysate to unbound drug AUC<sub>inf</sub> in plasma.
<sup>d</sup> Kp,uu (brain tissue) is calculated as the ratio of unbound drug concentration in tumors to that in plasma with time-matched values at tissue sampling.
BLQ, Below Limit of Quantitation
\*R<sup>2</sup> value of linear regression used for k<sub>el</sub> calculation was below 0.8. The k<sub>el</sub> constant is used in the AUC<sub>inf</sub> calculation.
ND, not determined.
<sup>‡</sup>Sampling time based on time since last dose of abemaciclib prior to surgery
1. Bao X, Wu J, Sanai N, Li J. Determination of total and unbound ribociclib in human plasma and brain tumor tissues using liquid chromatography coupled with tandem mass spectrometry. *J Pharm Biomed Anal*. Mar 20 2019;166:197–204. doi:10.1016/j.jpba.2019.01.017
2. Posocco B, Buzzo M, Poetto AS, et al. Simultaneous quantification of palbociclib, ribociclib and letrozole in human plasma by a new LC-MS/MS method for clinical application. *PLoS One*. 2020;15(2):e0228822. doi:10.1371/journal.pone.0228822

Patient 2 was a 22-year-old male who presented approximately five years following up-front therapy with surgery, radiation (60 Gy), temozolomide therapy followed by maintenance dosing of temozolomide and vaccine therapy; of his left frontal astrocytoma, IDH mutant, WHO Grade 4. Disease recurrence/progression was documented in the left frontal lobe with extension medially; with further tumor growth occurring post-repeat radiation therapy. After enrollment in the study, a stereotactic biopsy of the remaining non-contrast-enhancing tumor tissue was performed, and a microdialysis catheter was placed for prospective sampling (Fig. 2). Neuropharmacokinetic studies demonstrated tissue concentrations >10 nM and the patient agreed to start on concurrent abemaciclib and temozolomide maintenance courses for up to seven cycles.

Patient 3 was a 22-year-old male who presented after the second recurrence of a previously treated diffuse hemispheric glioma, H3 G34-mutant. He initially presented to his home oncology team one month after completion of temozolomide maintenance therapy, complaining of speech and swallowing difficulties. Imaging demonstrated widespread infiltration of the brainstem, with new tumor extension within the pons, cerebellar peduncles, and posterior limb of the right internal capsule. Approximately 7 weeks after receiving photon beam radiation to the brainstem and 2 doses of bevacizumab therapy, repeat imaging showed continued disease progression; yet clinical exam remained stable on decreasing steroids. After NIH protocol enrollment, patient 3 underwent a stereotactic biopsy of contrast-enhancing tumor tissue of the brainstem lesion, followed by microdialysis catheter placement within the pons. This patient tolerated brain dialysate sampling for 2 days without event. Pharmacology studies demonstrated abemaciclib dialysate and tumor tissue concentrations were greater than 10 nM and the patient agreed to restart abemaciclib with temozolomide for three cycles.

Patient 4 was a 35-year-old female with DMG, H3K27-altered, within the left thalamus and brainstem. She presented at second disease progression noted on scans post bevacizumab and randomized, double-blind, placebo-controlled ONC-201 therapy. Clinically, she was noted to have increased right-sided weakness and fatigue. After protocol enrollment, patient 4 underwent stereotactic biopsy of the FLAIR-hyperintense tumor tissue of the brainstem lesion, followed by microdialysis catheter placement in the peritumoral area and tolerated brain dialysate sampling without event. Abemaciclib tumor tissue concentrations were > 10 nM and thus it was recommended that abemaciclib be restarted with temozolomide. Two grade 3 adverse events were observed in pre-operative abemaciclib and one grade 3 adverse event was observed during maintenance abemaciclib/temozolomide treatment (lymphopenia and anemia). Possible/probable/definitely treatment-related adverse events for all patients are documented in Tables 3 and 4 related to abemaciclib alone or maintenance therapy of abemaciclib with temozolomide, respectively.

**Table 3.**
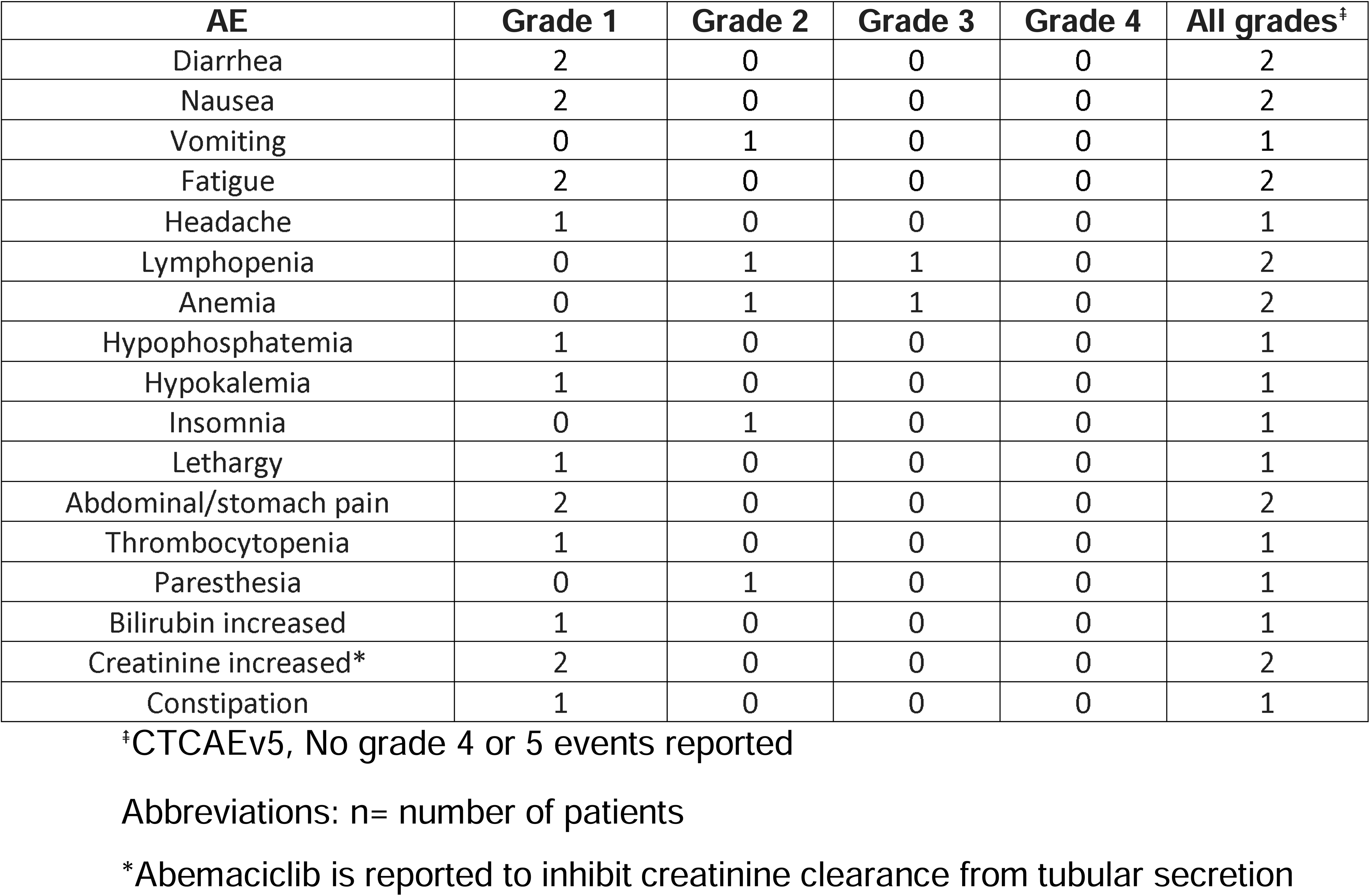
Possible/probable/definitely treatment related adverse events (AE) for patients receiving abemaciclib.

| **AE** | **Grade 1** | **Grade 2** | **Grade 3** | **Grade 4** | **All grades<sup>⇞</sup>** |
|---|---|---|---|---|---|
| Diarrhea | 2 | 0 | 0 | 0 | 2 |
| Nausea | 2 | 0 | 0 | 0 | 2 |
| Vomiting | 0 | 1 | 0 | 0 | 1 |
| Fatigue | 2 | 0 | 0 | 0 | 2 |
| Headache | 1 | 0 | 0 | 0 | 1 |
| Lymphopenia | 0 | 1 | 1 | 0 | 2 |
| Anemia | 0 | 1 | 1 | 0 | 2 |
| Hypophosphatemia | 1 | 0 | 0 | 0 | 1 |
| Hypokalemia | 1 | 0 | 0 | 0 | 1 |
| Insomnia | 0 | 1 | 0 | 0 | 1 |
| Lethargy | 1 | 0 | 0 | 0 | 1 |
| Abdominal/stomach pain | 2 | 0 | 0 | 0 | 2 |
| Thrombocytopenia | 1 | 0 | 0 | 0 | 1 |
| Paresthesia | 0 | 1 | 0 | 0 | 1 |
| Bilirubin increased | 1 | 0 | 0 | 0 | 1 |
| Creatinine increased* | 2 | 0 | 0 | 0 | 2 |
| Constipation | 1 | 0 | 0 | 0 | 1 |

<sup>⇞</sup>CTCAEv5, No grade 4 or 5 events reported
Abbreviations: n= number of patients
\*Abemaciclib is reported to inhibit creatinine clearance from tubular secretion

**Table 4.** Possible/probable/definitely treatment related adverse events (AE) for patients receiving combination therapy with abemaciclib and temozolomide (n=4)^⇞^

| **AE** | **Grade 1** | **Grade 2** | **Grade 3** | **Grade 4** | **All grades<sup>⇞</sup>** |
|---|---|---|---|---|---|
| Diarrhea | 1 | 0 | 0 | 0 | 1 |
| Nausea | 2 | 0 | 0 | 0 | 2 |
| Fatigue | 1 | 0 | 0 | 0 | 1 |
| Lymphopenia | 0 | 1 | 1 | 0 | 2 |
| Dyspepsia | 1 | 1 | 0 | 0 | 2 |
| Neutrophil count decreased | 1 | 2 | 0 | 0 | 3 |
| Myalgia | 1 | 0 | 0 | 0 | 1 |
| Creatinine increased<sup>*</sup> | 1 | 0 | 0 | 0 | 1 |
| WBC decreased | 1 | 2 | 0 | 0 | 3 |
| Anemia | 1 | 0 | 0 | 0 | 1 |
| Scalp pain | 1 | 0 | 0 | 0 | 1 |

<sup>⇞</sup>CTCAEv5, No grade 4 or 5 events reported
Abbreviations: n= number of patients
\*Abemaciclib is reported to inhibit creatinine clearance from tubular secretion

### In vitro recovery

The *in vitro* recovery of abemaciclib from the 70 Brain Catheter probe was determined to be 96 ± 2.8% from 3 independent experiments. With near complete recovery, direct microdialysate measurements were used in our assessments.

### Neuropharmacokinetics/dynamics

The pharmacokinetic parameters of total and unbound abemaciclib in plasma and brain are summarized in Table 2. We found abemaciclib plasma pharmacokinetics were comparable to historical data of the drug at steady state.^29^ Plasma concentrations of abemaciclib expectedly decreased over the 72 hours from the day of surgery (Fig. 3). While patients 1 and 2 both had cortical disease, they displayed differing brain abemaciclib dialysate neuropharmacokinetics, yet tumor tissue demonstrated equitable measurements. Brain tissue obtained at the time of surgical resection or biopsy was collected between approximately 3-7 hours after the last dose pre-operatively. As a group, brain tumor tissue total drug concentrations were all higher than plasma total drug values, except in patient 3. For patients 1 and 3, dialysate concentrations gradually decreased over 48 hours from the last dose. Interestingly, in patient 3, brain dialysate abemaciclib concentration in early sampling was higher than tissue measurements. For patients 2 and 4, brain dialysate concentrations were often lower than the level of quantification or detection, respectively. Specifically, patient 4 had drug levels below the limit of detection within dialysate, yet concentrations within biopsied tumor tissue was higher than some of the tissue sampled in patients 1 and 2 with cortical tumors. Patient 3 had low lying exposure in the microdialysate that remained fairly consistent across all time points. Collectively, the Kp,uu, assessed by the AUC ratio of brain dialysate to plasma unbound drug, range 0.25 – 1.61 in 3 patients, while the range of Kp,uu in brain tissue was 1.17-4.96. These values are expectedly higher than Kp,uu values predicted by a physiologically-based pharmacokinetic modeling for abemaciclib in normal, non-disrupted human brain.^41^ Previous studies demonstrated abemaciclib is a substrate of both multi-drug resistance proteins, P-glycoprotein and BCRP, resulting in rodent brain Kp,uu of 0.03 and 0.11 (mouse and rat, respectively). However, a more recent study with MDCKII cells stably expressing human P-glycoprotein and BCRP suggests abemaciclib is not a substrate of human P-glycoprotein, but instead only a weak substrate of human BCRP.^47,48^ These findings are consistent with the PBPK model predicting a Kp,uu of approximately 1 for abemaciclib in normal human brain.^41^ Therefore, our observed Kp,uu values of >1 in tumor samples are likely attributable to the disrupted blood-brain barrier in tumors, together with intratumoral trapping of this weakly basic drug within the relatively acidic tumor microenvironment. A similar mechanism has been proposed to explain the brain tumor penetration of ribociclib in patients with glioblastoma.^41,49^ Additionally, unbound fraction measurements in brain homogenates by equilibrium dialysis can overestimate free drug for lipophilic weak bases such as abemaciclib.

**Figure 3.**
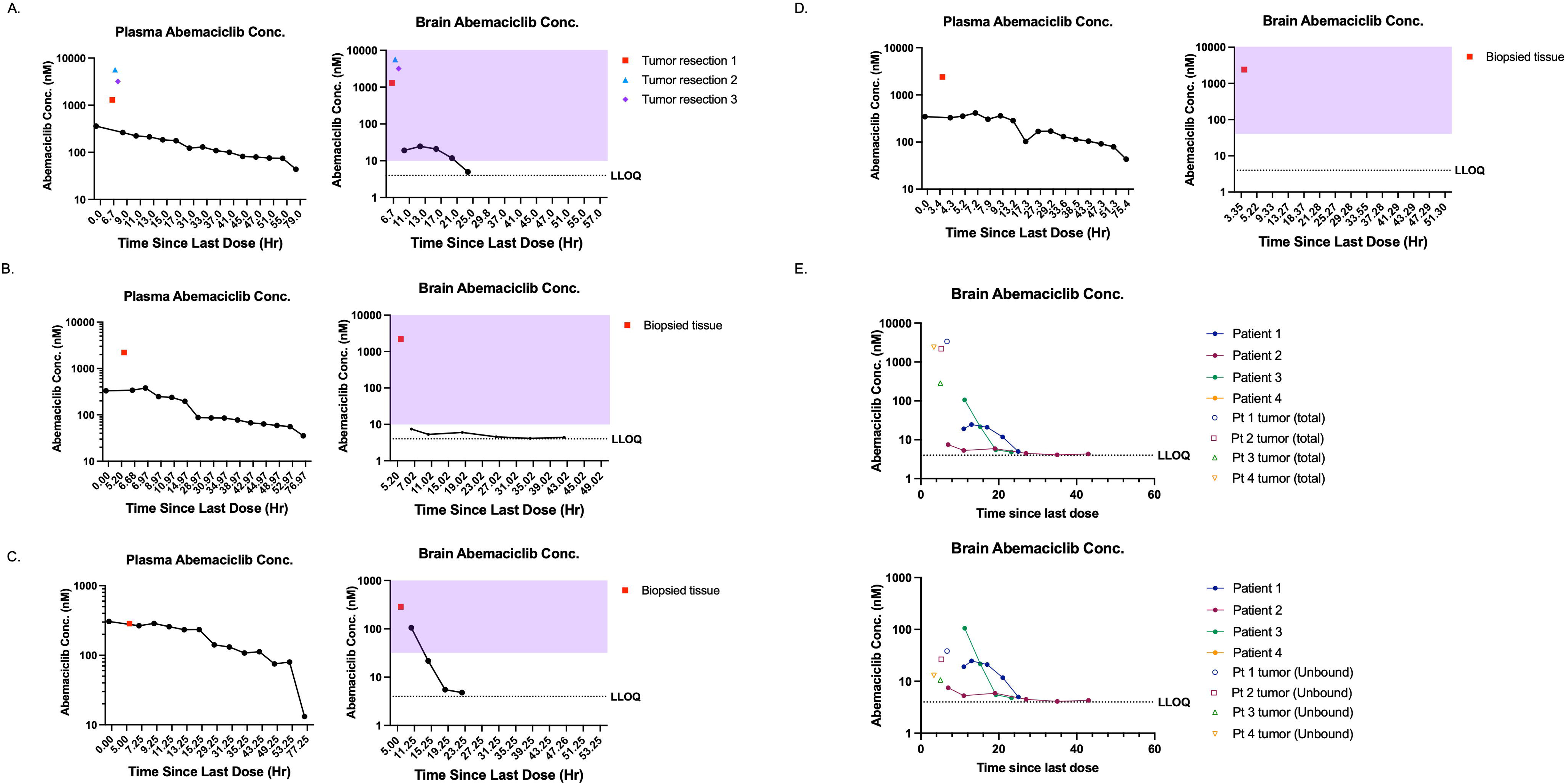
Abemaciclib plasma and brain tumor pharmacokinetics. Plasma and brain dialysate concentrations were highest at the time closest to the last dose, and three tissue samples denoted > 10nM concentration in patient 1 (A). Both plasma and brain biopsy samples demonstrated high abemaciclib concentrations, while brain dialysate levels remained below the threshold for the restart of therapy in patient 2 (B). Early brain dialysate abemaciclib levels were higher than those in the biopsied tissue in patient 3 (C). Abemaciclib levels were undetectable in brain dialysate, and biopsied tissue was > 10nM in patient 4 (D). Collective brain abemaciclib concentrations over time for patients 1-4 (E).

Post treatment resections/biopsies were stained for Ki-67. Three samples demonstrated a Ki-67 staining index <1% (Patients 2, 3, 4). One patient had an index of approximately 20% (Patient 1). Pretreatment biopsies were obtained from outside hospitals/institutes with small amount of tissue obtained, which precluded us from performing robust pharmacodynamic studies on all tissue. Notably, post treatment staining outcomes correspond with the clinical findings of each patient who qualified to receive maintenance therapy.

### Maintenance Course

Patients 1-4 all had tissue abemaciclib concentrations above the therapeutically active level of 10 nM (Fig. 4). Patient 1 progressed rapidly and did not receive any postoperative chemotherapeutic treatment. While patient 1 experienced a rapid decline from disease progression and was unable to restart therapy, all other patients went on to receive ≥ 3 cycles of maintenance abemaciclib (150mg) oral daily for 28 days with temozolomide (200mg/m^2^) oral daily for 5 days.

**Figure 4.**
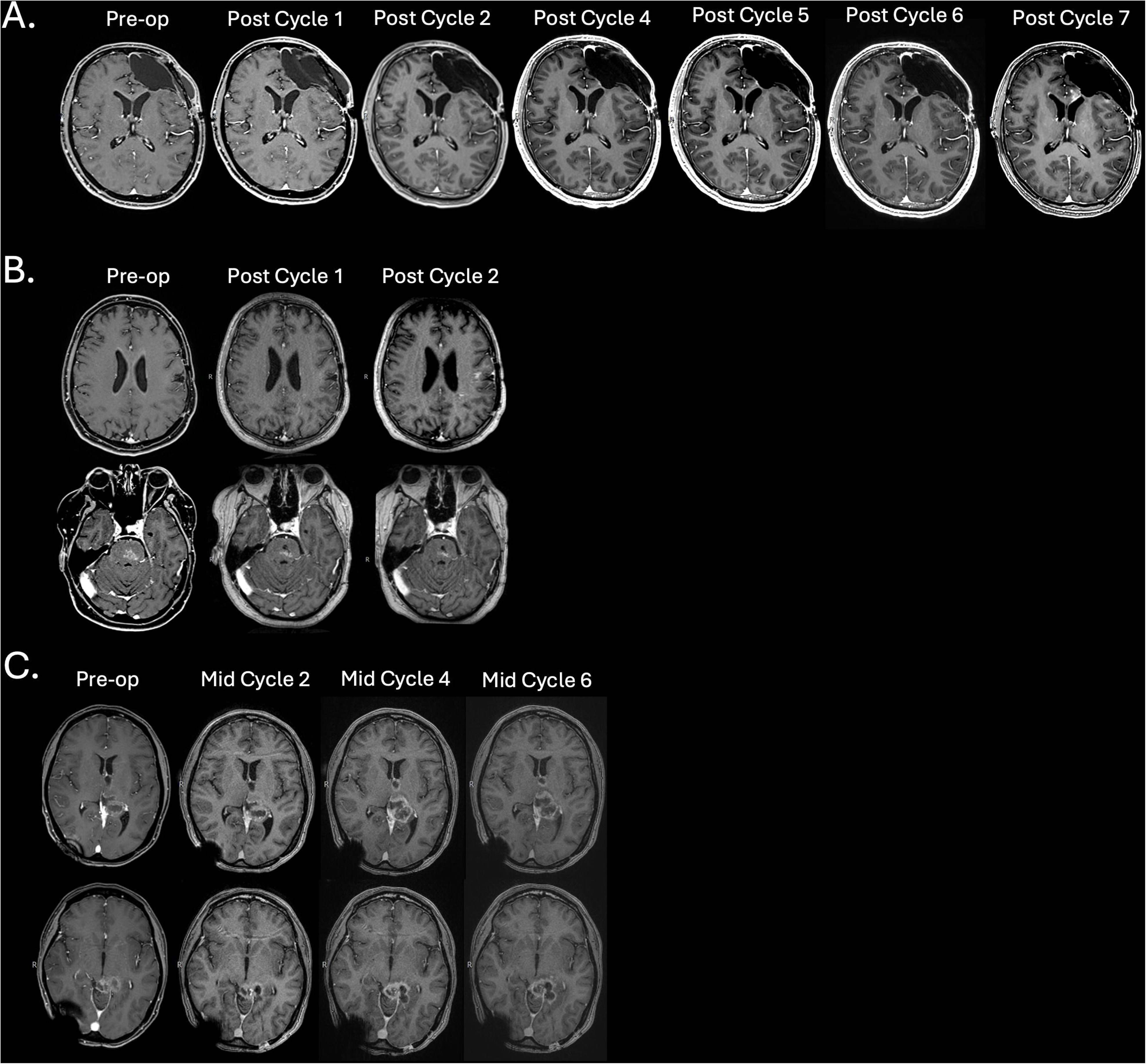
Radiologic imaging during maintenance therapy. Patient 2 demonstrates stable disease in the frontoparietal region until post cycle 2 with increased enhancement along surgical cavity borders. Further increased enhancement extending into the genu of the corpus callosum is seen post cycle 6, along with ependymal spread (A). Pontine enhancing lesions decreased in size during maintenance therapy, while left frontotemporal enhancement increased post-cycle 2, requiring discontinuation of therapy in patient 3 (B). Patient 4 remained on maintenance therapy with eventual progressive increased size of necrotic heterogeneously enhancing lesion mid-cycle 6, at which point therapy was discontinued (C).

Patient 2 went on to receive seven cycles (approximately 207 days) of abemaciclib and temozolomide. After cycle 3, the ANC of patient 2 was noted to be <1500/mm^3^ persistently for 10 days, requiring suspension of treatment until ANC return to baseline. Patient 2 was then restarted on lower-dose abemaciclib (100mg po BID x 28 days) and temozolomide (150mg/m^2^ po daily x 5 days), and repeat labs did not require further dose adjustments. Despite a stable clinical exam with a high KPS score of >90, he complained of increasing fatigue and sleep disturbances. Repeat imaging at the beginning of cycle 8 revealed progressive disease at the site of biopsy, and confirmation of recurrent disease was determined after a repeat biopsy.

Patient 3 received a total of three cycles of therapy. Despite being previously well controlled for seizure disorder, by mid-cycle 3, he was noted to have worsening dysphagia and increased seizure activity, requiring increased antiepileptics. Frequent hospitalizations for increased seizure activity and presumed aspiration pneumonia required suspension of therapy. Once repeat imaging confirmed progressive disease with abnormal flair signal in the midline area and disease progression of the cortical-based tumor bed, trial therapy was stopped. The patient went on to receive alternative disease-directed therapy, then eventually entered hospice care until death.

Patient 4 tolerated standard dosing of abemaciclib and temozolomide until cycle 3, when she was noted to have an ANC<1500/mm^3^ persistently for 7 days, requiring suspension of treatment until ANC returned to baseline. Therapy was restarted at reduced doses of abemaciclib 100mg po BID x 28 days and temozolomide 150mg/m^2^ po daily x 5 days. This patient remained on maintenance therapy until mid-cycle 6, with stable clinical exam, yet radiologic imaging demonstrated progressive disease (Fig. 5).

**Figure 5.**
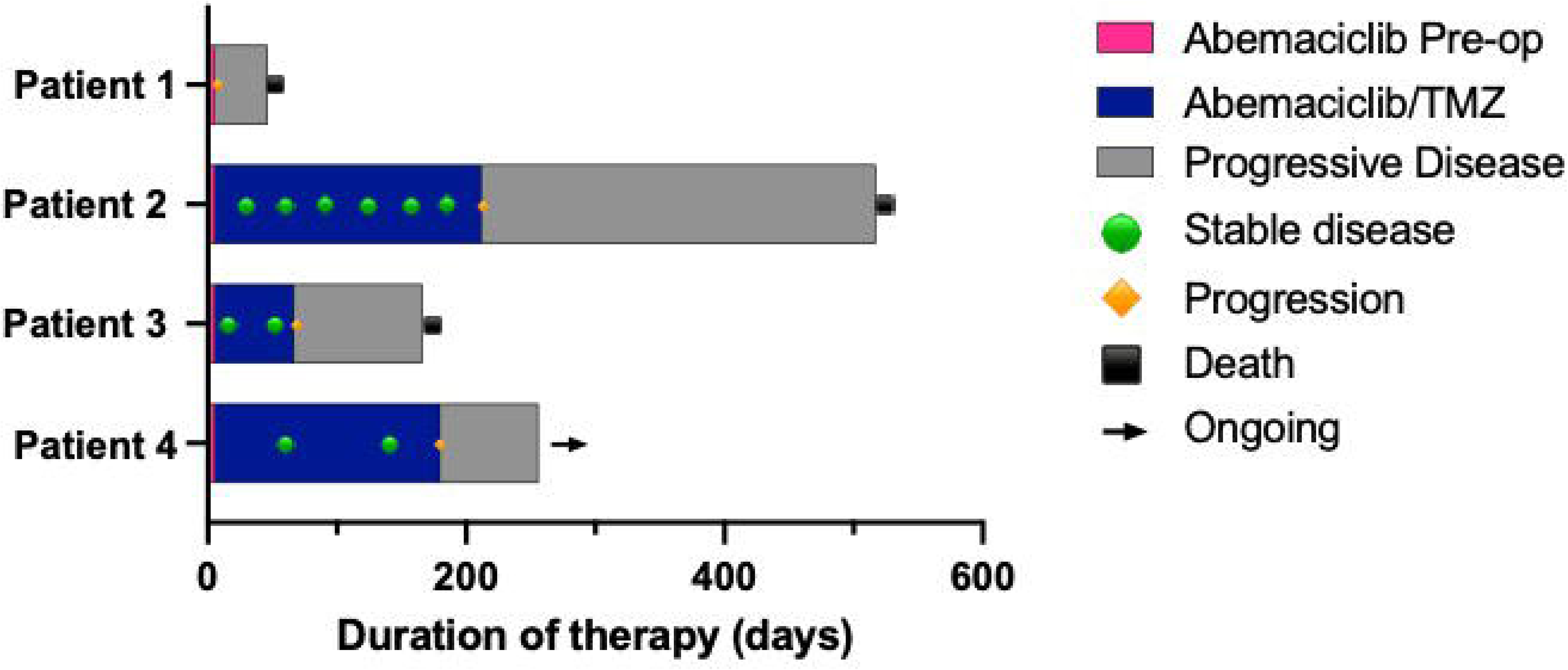
Swimmer’s plot of treatment duration.

### Adverse Effects/Toxicities

The most common adverse events during pre-operative abemaciclib were diarrhea and abdominal/stomach pain, which were minimal and not present during maintenance courses (Table 3). The most common adverse events during maintenance therapy were neutropenia and WBC decreased. Grade 3 lymphopenia was noted in Patient 2, yet did not require dose adjustments. Only Grade 1 nausea and diarrhea were noted, and managed with antiemetics and antidiarrheals were administered as needed (Table 4). Only two patients experienced headaches, which could be attributed to surgery or abemaciclib, and resolved with pain medication. No subjects required increased steroid dosing immediately post-surgery. No unanticipated adverse events were noted from abemaciclib administration before surgery or from microdialysis catheter sample collections. Patient 2 was noted to have grade 2 neutropenia at the end of cycle 3, requiring drug suspension x 10 days. Once repeat labs returned to baseline, cycle 4 was restarted at lower dosing, per protocol (Abemaciclib 100mg po BID x 28 days and Temozolomide 150mg/m^2^ po daily x 5 days). After catheter removal, Patient 3 experienced a transient (<6 hours) worsening of left-sided weakness, which improved after physical and occupational therapy.

Additionally, approximately two days after surgery, patient 3 complained of worsening swallowing difficulties. A barium swallow demonstrated disorganized oropharyngeal dysphagia with frank airway invasion of barium across textures/trials. With an increase of steroids to 4mg BID (from 2mg BID), symptoms improved, and repeat swallow evaluation demonstrated improvement with no noted aspiration with thickened feeds. Patient 4 went on to receive 3 maintenance cycles before displaying signs of disease progression, noted by seizure activity and worsening swallowing dysfunction. Patient 4 required pre- and post-operative steroids for right-sided weakness attributed to disease infiltration. Steroids were weaned off over 1 month during cycle 1 of maintenance therapy.

Both Patients 2 and 4 required dose reductions due to neutropenia. Patient 2 required a dose reduction during cycle 4, and patient 4 during cycle 3. Per protocol, with an ANC <1500/mm^3^, requiring suspension of treatment until return to baseline during maintenance therapy, drug dosing was suspended until toxicity resolved to baseline or Grade 1, ranging from 7-10 days. They both resumed therapy at reduced dosing - abemaciclib 100mg po BID and temozolomide po 150mg/m^2^ po daily x 5 days.

## Discussion

While standard of care for HGG includes maximally safe surgical resection, surgical intervention in cases of diffuse midline glioma has significantly evolved over the last two decades.^50–52^ In large academic settings, it is more common to biopsy DMG and obtain diagnostic tissue, in order to direct clinical care and trial enrollment.^52^ While biopsy findings for this aggressive disease have mainly guided molecularly targeted therapies, little research has been performed to identify drug pharmacokinetics informative for treatment response or disease prognosis. This disconnect leaves the neurooncology research community unaware of real-time drug levels affecting treatment response dynamics. Determination of disease status and evaluation of treatment response are forced to rely on brain imaging and/or changes in clinical exam.

Our studies evaluated abemaciclib penetration across the CNS, specifically within cortex and midline brain. In our study, abemaciclib brain dialysate concentrations were found at steady state to range, from below the limit of detection to 105.8 nM. In previous studies, sampled cerebrospinal fluid levels of abemaciclib at steady state ranged from 4.3–29.0 nM.^29^ These high abemaciclib values within brain extracellular fluid and cerebrospinal fluid favor abemaciclib’s high affinity towards CDK4 inhibition.^41^ We found that abemaciclib measured brain tissue drug levels (total and unbound) exceeded the dissociation constant (K*_i_* = 0.6 nM) for CDK4/cyclin D1 complex, as well as, *in vitro* IC_50_ for CDK4 inhibition of 2nM.^30,41,43^ These findings further point to the potential clinical benefit of prolonged therapy.

Collectively, we found that the use of intratumoral microdialysis sampling in both cortical and midline regions was safe and tolerable in patients with malignant glioma. This feasibility and haste in determining systemic vs. intratumoral abemaciclib values ensured timely reporting to determine the next options of therapy (abemaciclib restart vs. another treatment). Previous studies have outlined use of Ki-67 label indices >20% correlation to aggressive disease with poorer survival.^53^ While pre-treatment glioma tissue was scarce for pharmacodynamic testing, post abemaciclib tissue staining resulted in <1% Ki-67 level indices in patients 2-4 and approximately 20% in patient 1. These low Ki-67 label indices support previous clinical studies in 76 HR^+^/HER2^-^ breast cancer patients treated with the cytostatic agent abemaciclib alone who displayed a geometric mean change of -91% Ki-67 expression in tissue staining, post monotherapy.^54^ All four patients exceeded the threshold of 10 nM abemaciclib within tumor tissue and dialysate fluid demonstrated greater than 10 nM for only patients 1 and 3. We found that for intratumoral abemaciclib measurements, tissue sampling demonstrated superior reliability to microdialysis sampling, with regards to reliability. Variations in tumor tissue vascularization are likely attributable to intrapatient resection tissue variability, as seen in patient 1 with three samples collected at time of resection and mean values reported and interpatient variability between patients 1-4 (Supp. Data File 1). Specifically, abemaciclib’s predilection for tissue over plasma resulted in tumor concentrations greater than plasma and high unbound drug levels.^41,42,55^ Thus, because of abemaciclib’s highly hydrophobic nature, serial microdialysis sampling, regardless of location, was not found to be better than measurements taken within tumor tissue.

We acknowledge several limitations of the design and findings of this clinical study. First, there were only four patients enrolled on study who were evaluable for response. Of the four patients, only two had midline disease involvement. Adults diagnosed with diffuse midline glioma is rare, which resulted in challenges with steady and large trial patient enrollment numbers. These small numbers make it very difficult to draw real-world comparative applications and conclusions regarding the stated findings. Secondly, we found that drug concentration varied with the location of catheter placement. Specifically, when the catheter tip was located near a large surgical cavity (patient 2) or an ambient cistern (patient 4), abemaciclib measurements were lower compared to drug concentrations measured when the catheter was placed in deep tissue structures. Specifically for patient 4, dialysate values were below the limit of detection while her tissue concentration was 2400 nM; which denotes a recovery and/or microdialysis placement issue rather than an absence of drug. This lack of data obtained from dialysate recovery necessitated determining restart eligibility solely by biopsied tumor tissue levels; further demonstrating the limitations of use of brain microdialysis in this patient population. Historically, safe catheter tip placement is dependent on many factors - tumor location, tumor size, disease infiltrative quality, tumor-associated edema, and optimized postsurgical quality of life. For this study, only one catheter was used to measure drug concentrations. Akin to previous neurooncologic studies, which used several microdialysis catheters to sample at varied locations both in contrast and non-contrast enhancing areas, our studies, if they included the same, may have yielded a different picture of heterogeneous abemaciclib permeability across the cortex and midline structures.^27,56^ Thus, future studies may benefit from multiple microdialysis catheter placements or varied tissue sampling locations to give a more detailed picture of CNS drug entry over time within these midline tumors. Perfect placement of microdialysis catheters would include membranes being no less than 5 mm in proximity to any CSF space for optimal extracellular tissue dialysate recovery. Yet there are significant practical considerations that preclude such placements. Namely, in the perioperative setting, tissue shifts and the creation of a new surgical cavity limit non-eloquent tumor-involved tissue availability. While this study was designed with the aim of such placement, we observed only comparable sampling of dialysis and tissue values in 50% of the patients. Future directions may consider the use of rigid stereotactic placement of catheters, as has been performed in previous studies, so as to optimize sample recovery.^21^ Lastly, for patient 4, pre-surgical steroids were given to address tumor-associated edema, which was causing increased right-sided weakness.

Additionally, patients 3 and 4 received anti-VEGF therapy prior to enrollment in the study (>2 weeks from enrollment, per inclusion criteria). Specifically, bevacizumab has a long half-life of 20 days, accounting for up to 5 half-lives, therapeutic levels of this agent may remain circulating for up to 100 days.^57^ Both steroids and anti-VEGF/VEGF receptor therapies (while on treatment and post-discontinuation) have been linked to decreased permeability of the blood-brain barrier/blood-tumor barrier, which has the potential to influence CNS abemaciclib levels.^58,59^ Thus, agents such as these should be taken into account in future studies, if possible, extending exposure times prior to surgical intervention which is aimed at assessing drug permeability.

Overall, we found abemaciclib levels in the brain to be above the threshold needed to inhibit CDK4 for cortical and midline gliomas. Abemaciclib administered daily was tolerated with minimal side effects pre and post-operatively. Three patients had disease stabilization for ≥ three cycles with the combination of abemaciclib and temozolomide. While small enrollment numbers precluded efficacy of such an agent, these novel findings provide evidence for future opportunities to test other hydrophobic and hydrophilic agents with real-time pharmacokinetics, as well as multi-sampling of tissue, to better predict disease responses. While limited, our findings create a path towards better understanding of the relationship between CNS drug distribution in malignant glioma to treatment responses, as evidenced by serial imaging and clinical exams. Thus, it is imperative for the neuro-oncologic research community to remain engaged in exploring the many facets of drug permeability across the blood-tumor barrier, to make informed treatment choices for all individuals with adult-type diffuse and pediatric-type diffuse high-grade gliomas.

## Declarations

### Ethics approval and consent to participate

All patients were consented for clinical trial participation on IRB approved NIH trials. Clinical trial registry: NCT05413304; 06/0/22

### Consent for publication

All authors consent to publication of data and findings. All authors have contributed to the manuscript and read and approved the final version.

### Availability of data and materials

Underlying deidentified data for this article can be accessed through Supporting Data File 1 download. Additional data will be made available upon reasonable request to the corresponding author.

### Authorship

DB, MF, JG, BW, KS, DAH, JL, WDF, SMH and SJ contributed to the protocol design and intellectual content. DAH and SJ analyzed the imaging of patients and interpreted the findings. YJ, TP, CP, RA, TM, KS, WDF collected samples for pharmacologic processing. DB and JH performed neurosurgical tumor resection/biopsy and catheter placement in all patients. SJ, MF, JD, SMH and KS were involved in the data analysis and interpretation for the graphical display. SJ, JD, and MF consented patients, provided neuro-oncology support, coordinated supportive staff engagement, and were major contributors in writing the manuscript.

## Acknowledgments

The contributions of the NIH author(s) were made as part of their official duties as NIH federal employees, and are in compliance with agency policy requirements, and are considered Works of the United States Government. However, the findings and conclusions presented in this paper are those of the author(s) and do not necessarily reflect the views of the NIH or the U.S. Department of Health and Human Services. We are appreciative of the patients and families who agreed to participate on the study requiring ICU admission, catheter placement and frequent neurologic monitoring. We are also thankful for the supportive ICU, nursing, surgical, and research staff who assisted with clinical care, trial execution, and enrollment assessment of study patients. The authors thank Drs. Edjah Nduom and Roger Packer for clinical expertise in clinical protocol conception and design.

## References

1. Louis DN, Perry A, Wesseling P, et al. The 2021 WHO Classification of Tumors of the Central Nervous System: a summary. Neuro-Oncology. 2021;23(8):1231–1251. doi:10.1093/neuonc/noab106

2. Gupta N, Goumnerova LC, Manley P, et al. Prospective feasibility and safety assessment of surgical biopsy for patients with newly diagnosed diffuse intrinsic pontine glioma. Neuro-oncology. Oct 9 2018;20(11):1547–1555. doi:10.1093/neuonc/noy070

3. Mueller S, Jain P, Liang WS, et al. A pilot precision medicine trial for children with diffuse intrinsic pontine glioma-PNOC003: A report from the Pacific Pediatric Neuro-Oncology Consortium. International journal of cancer. Oct 1 2019;145(7):1889–1901. doi:10.1002/ijc.32258

4. Gaillard PJ, Appeldoorn CC, Dorland R, et al. Pharmacokinetics, brain delivery, and efficacy in brain tumor-bearing mice of glutathione pegylated liposomal doxorubicin (2B3-101). PLoS One. 2014;9(1):e82331. doi:10.1371/journal.pone.0082331

5. de Vries NA, Beijnen JH, Boogerd W, van Tellingen O. Blood-brain barrier and chemotherapeutic treatment of brain tumors. Expert Rev Neurother. Aug 2006;6(8):1199–209. doi:10.1586/14737175.6.8.1199

6. Arvanitis CD, Ferraro GB, Jain RK. The blood–brain barrier and blood–tumour barrier in brain tumours and metastases. Nature Reviews Cancer. 2020/01/01 2020;20(1):26–41. doi:10.1038/s41568-019-0205-x

7. van Tellingen O, Yetkin-Arik B, de Gooijer MC, Wesseling P, Wurdinger T, de Vries HE. Overcoming the blood-brain tumor barrier for effective glioblastoma treatment. Drug Resist Updat. Mar 2015;19:1–12. doi:10.1016/j.drup.2015.02.002

8. Karschnia P, Smits M, Reifenberger G, et al. A framework for standardised tissue sampling and processing during resection of diffuse intracranial glioma: joint recommendations from four RANO groups. Lancet Oncol. Nov 2023;24(11):e438–e450. doi:10.1016/s1470-2045(23)00453-9

9. Singh K, Hotchkiss KM, Parney IF, et al. Correcting the drug development paradigm for glioblastoma requires serial tissue sampling. Nat Med. Oct 2023;29(10):2402–2405. doi:10.1038/s41591-023-02464-8

10. Dalmage MR, Nwankwo A, Sur H, Nduom E, Jackson S. A scoping review of pediatric microdialysis: A missed opportunity for microdialysis in the pediatric neuro-oncology setting. Neurooncol Adv. Jan–Dec 2022;4(1):vdac171. doi:10.1093/noajnl/vdac171

11. Chen E, Ling AL, Reardon DA, Chiocca EA. Lessons learned from phase 3 trials of immunotherapy for glioblastoma: Time for longitudinal sampling? Neuro Oncol. Feb 2 2024;26(2):211–225. doi:10.1093/neuonc/noad211

12. Mueller T, Laternser S, Guerreiro Stücklin AS, et al. Real-time drug testing of paediatric diffuse midline glioma to support clinical decision making: The Zurich DIPG/DMG centre experience. Eur J Cancer. Oct 26 2022;178:171–179. doi:10.1016/j.ejca.2022.10.014

13. League-Pascual JC, Lester-McCully CM, Shandilya S, et al. Plasma and cerebrospinal fluid pharmacokinetics of select chemotherapeutic agents following intranasal delivery in a non-human primate model. J Neurooncol. May 2017;132(3):401–407. doi:10.1007/s11060-017-2388-x

14. Ostrom QT, Shoaf ML, Cioffi G, et al. National-level overall survival patterns for molecularly-defined diffuse glioma types in the United States. Neuro Oncol. Apr 6 2023;25(4):799–807. doi:10.1093/neuonc/noac198

15. Hamisch C, Kickingereder P, Fischer M, Simon T, Ruge MI. Update on the diagnostic value and safety of stereotactic biopsy for pediatric brainstem tumors: a systematic review and meta-analysis of 735 cases. Journal of neurosurgery Pediatrics. Sep 2017;20(3):261–268. doi:10.3171/2017.2.Peds1665

16. Hoffman LM, DeWire M, Ryall S, et al. Spatial genomic heterogeneity in diffuse intrinsic pontine and midline high-grade glioma: implications for diagnostic biopsy and targeted therapeutics. Acta neuropathologica communications. Jan 4 2016;4:1. doi:10.1186/s40478-015-0269-0

17. Blakeley JO, Olson J, Grossman SA, He X, Weingart J, Supko JG. Effect of blood brain barrier permeability in recurrent high grade gliomas on the intratumoral pharmacokinetics of methotrexate: a microdialysis study. Journal of neuro-oncology. Jan 2009;91(1):51–8. doi:10.1007/s11060-008-9678-2

18. Elmquist WF, Sawchuk RJ. Application of microdialysis in pharmacokinetic studies. Pharmaceutical research. Mar 1997;14(3):267–88.

19. Grossman R, Tyler B, Rudek MA, et al. Microdialysis measurement of intratumoral temozolomide concentration after cediranib, a pan-VEGF receptor tyrosine kinase inhibitor, in a U87 glioma model. Cancer chemotherapy and pharmacology. Jul 2013;72(1):93–100. doi:10.1007/s00280-013-2172-3

20. Jackson S, Weingart J, Nduom EK, et al. The effect of an adenosine A2A agonist on intra-tumoral concentrations of temozolomide in patients with recurrent glioblastoma. Fluids and barriers of the CNS. Jan 15 2018;15(1):2. doi:10.1186/s12987-017-0088-8

21. Lynes J, Jackson S, Sanchez V, et al. Cytokine Microdialysis for Real-Time Immune Monitoring in Glioblastoma Patients Undergoing Checkpoint Blockade. Neurosurgery. Apr 1 2019;84(4):945–953. doi:10.1093/neuros/nyy392

22. Portnow J, Badie B, Chen M, Liu A, Blanchard S, Synold TW. The neuropharmacokinetics of temozolomide in patients with resectable brain tumors: potential implications for the current approach to chemoradiation. Clin Cancer Res. Nov 15 2009;15(22):7092–8. doi:10.1158/1078-0432.CCR-09-1349

23. Portnow J, Badie B, Liu X, et al. A pilot microdialysis study in brain tumor patients to assess changes in intracerebral cytokine levels after craniotomy and in response to treatment with a targeted anti-cancer agent. Journal of neuro-oncology. May 2014;118(1):169–77. doi:10.1007/s11060-014-1415-4

24. Portnow J, Badie B, Markel S, et al. A neuropharmacokinetic assessment of bafetinib, a second generation dual BCR-Abl/Lyn tyrosine kinase inhibitor, in patients with recurrent high-grade gliomas. European journal of cancer (Oxford, England : 1990). May 2013;49(7):1634–40. doi:10.1016/j.ejca.2013.01.001

25. Jørgensen AR, Hansen J, Bue M, Hanberg P, Stilling M. Microdialysis as a sampling tool for the chemotherapeutic agent Doxorubicin. Journal of Pharmaceutical and Biomedical Analysis. 2024/02/15/2024;239:115872. 10.1016/j.jpba.2023.115872

26. Portnow J, Synold TW, Badie B, et al. Neural Stem Cell-Based Anticancer Gene Therapy: A First-in-Human Study in Recurrent High-Grade Glioma Patients. Clin Cancer Res. Jun 15 2017;23(12):2951–2960. doi:10.1158/1078-0432.CCR-16-1518

27. Habashy KJ, Synold TW, Feng Y, et al. Pharmacokinetic Analysis of Carboplatin and Fluorescein Brain Retention following Ultrasound-Based Blood-Brain Barrier Opening. Clin Cancer Res. Aug 14 2025;31(16):3562–3570. doi:10.1158/1078-0432.CCR-25-0080

28. Barroso-Sousa R, Shapiro GI, Tolaney SM. Clinical Development of the CDK4/6 Inhibitors Ribociclib and Abemaciclib in Breast Cancer. Breast care (Basel, Switzerland). Jun 2016;11(3):167–73. doi:10.1159/000447284

29. Patnaik A, Rosen LS, Tolaney SM, et al. Efficacy and Safety of Abemaciclib, an Inhibitor of CDK4 and CDK6, for Patients with Breast Cancer, Non-Small Cell Lung Cancer, and Other Solid Tumors. Cancer discovery. Jul 2016;6(7):740–53. doi:10.1158/2159-8290.CD-16-0095

30. Tolaney SM, Sahebjam S, Rhun EL, et al. A Phase II Study of Abemaciclib in Patients with Brain Metastases Secondary to Hormone Receptor-Positive Breast Cancer. Clin Cancer Res. Oct 15 2020;26(20):5310–5319. doi:10.1158/1078-0432.CCR-20-1764

31. Rahman R, Trippa L, Lee EQ, et al. Inaugural Results of the Individualized Screening Trial of Innovative Glioblastoma Therapy: A Phase II Platform Trial for Newly Diagnosed Glioblastoma Using Bayesian Adaptive Randomization. J Clin Oncol. Dec 20 2023;41(36):5524–5535. doi:10.1200/jco.23.00493

32. Gupta TR, Polley M-YC, Redd R, et al. Treatment Effect Reanalysis of the Randomized Individual Screening Trial of Innovative Glioblastoma Therapy in Newly Diagnosed Glioblastoma With External Control Data. Journal of Clinical Oncology. 2026;44(21):2048–2058. doi:10.1200/jco-25-01586

33. DeWire M, Fuller C, Hummel TR, et al. A phase I/II study of ribociclib following radiation therapy in children with newly diagnosed diffuse intrinsic pontine glioma (DIPG). Journal of neuro-oncology. Sep 2020;149(3):511–522. doi:10.1007/s11060-020-03641-2

34. DeWire M, Lazow M, Campagne O, et al. Phase I study of ribociclib and everolimus in children with newly diagnosed DIPG and high-grade glioma: A CONNECT pediatric neuro-oncology consortium report. Neurooncol Adv. Jan–Dec 2022;4(1):vdac055. doi:10.1093/noajnl/vdac055

35. Tomita Y, Link G, Ge Y, et al. Effects of combination therapy of a CDK4/6 and MEK inhibitor in diffuse midline glioma preclinical models. PloS one. 2025;20(12):e0323235. doi:10.1371/journal.pone.0323235

36. Zuo P, Li Y, Wang T, et al. A novel CDK4/6 inhibitor combined with irradiation demonstrates potent anti-tumor efficacy in diffuse midline glioma. Journal of neuro-oncology. May 2023;163(1):159–171. doi:10.1007/s11060-023-04323-5

37. Sun Y, Sun Y, Yan K, et al. Potent anti-tumor efficacy of palbociclib in treatment-naïve H3.3K27M-mutant diffuse intrinsic pontine glioma. EBioMedicine. May 2019;43:171–179. doi:10.1016/j.ebiom.2019.04.043

38. Barton KL, Misuraca K, Cordero F, et al. PD-0332991, a CDK4/6 inhibitor, significantly prolongs survival in a genetically engineered mouse model of brainstem glioma. PLoS One. 2013;8(10):e77639. doi:10.1371/journal.pone.0077639

39. Bao X, Wu J, Sanai N, Li J. Determination of total and unbound ribociclib in human plasma and brain tumor tissues using liquid chromatography coupled with tandem mass spectrometry. J Pharm Biomed Anal. Mar 20 2019;166:197–204. doi:10.1016/j.jpba.2019.01.017

40. Posocco B, Buzzo M, Poetto AS, et al. Simultaneous quantification of palbociclib, ribociclib and letrozole in human plasma by a new LC-MS/MS method for clinical application. PLoS One. 2020;15(2):e0228822. doi:10.1371/journal.pone.0228822

41. Li J, Jiang J, Wu J, Bao X, Sanai N. Physiologically Based Pharmacokinetic Modeling of Central Nervous System Pharmacokinetics of CDK4/6 Inhibitors to Guide Selection of Drug and Dosing Regimen for Brain Cancer Treatment. Clin Pharmacol Ther. Feb 2021;109(2):494–506. doi:10.1002/cpt.2021

42. Margaryan T, Elliott M, Sanai N, Tovmasyan A. Simultaneous determination of LY3214996, abemaciclib, and M2 and M20 metabolites in human plasma, cerebrospinal fluid, and brain tumor by LC-MS/MS. J Pharm Anal. Aug 2022;12(4):601–609. doi:10.1016/j.jpha.2022.05.003

43. Gelbert LM, Cai S, Lin X, et al. Preclinical characterization of the CDK4/6 inhibitor LY2835219: in-vivo cell cycle-dependent/independent anti-tumor activities alone/in combination with gemcitabine. Invest New Drugs. Oct 2014;32(5):825–37. doi:10.1007/s10637-014-0120-7

44. Wen PY, van den Bent M, Vogelbaum MA, Chang SM. RANO 2.0: The revised Response Assessment in Neuro-Oncology (RANO) criteria for high- and low-grade glial tumors in adults designed for the future. Neuro Oncol. Jan 5 2024;26(1):2–4. doi:10.1093/neuonc/noad189

45. Wen PY, van den Bent M, Youssef G, et al. RANO 2.0: Update to the Response Assessment in Neuro-Oncology Criteria for High- and Low-Grade Gliomas in Adults. J Clin Oncol. Nov 20 2023;41(33):5187–5199. doi:10.1200/jco.23.01059

46. Nduom EK, Glod J, Brown DA, et al. Clinical protocol: Feasibility of evaluating abemaciclib neuropharmacokinetics of diffuse midline glioma using intratumoral microdialysis. PLoS One. 2023;18(9):e0291068. doi:10.1371/journal.pone.0291068

47. Raub TJ, Wishart GN, Kulanthaivel P, et al. Brain Exposure of Two Selective Dual CDK4 and CDK6 Inhibitors and the Antitumor Activity of CDK4 and CDK6 Inhibition in Combination with Temozolomide in an Intracranial Glioblastoma Xenograft. Drug Metabolism and Disposition. 2015;43(9):1360–1371. doi:10.1124/dmd.114.062745

48. Fridén M, Bergström F, Wan H, et al. Measurement of unbound drug exposure in brain: modeling of pH partitioning explains diverging results between the brain slice and brain homogenate methods. Drug Metab Dispos. Mar 2011;39(3):353–62. doi:10.1124/dmd.110.035998

49. Tien AC, Li J, Bao X, et al. A Phase 0 Trial of Ribociclib in Recurrent Glioblastoma Patients Incorporating a Tumor Pharmacodynamic- and Pharmacokinetic-Guided Expansion Cohort. Clin Cancer Res. Oct 1 2019;25(19):5777–5786. doi:10.1158/1078-0432.Ccr-19-0133

50. Sheikh SR, Recinos VMR, Thompson EM, et al. The role of brainstem biopsy and targeted therapies in pediatric diffuse midline glioma/diffuse intrinsic pontine glioma. Front Oncol. 2024;14:1504440. doi:10.3389/fonc.2024.1504440

51. Biery MC, Noll A, Myers C, et al. A Protocol for the Generation of Treatment-naïve Biopsy-derived Diffuse Intrinsic Pontine Glioma and Diffuse Midline Glioma Models. J Exp Neurol. Dec 2020;1(4):158–167. doi:10.33696/Neurol.1.025

52. Williams JR, Young CC, Vitanza NA, et al. Progress in diffuse intrinsic pontine glioma: advocating for stereotactic biopsy in the standard of care. Neurosurg Focus. Jan 1 2020;48(1):E4. doi:10.3171/2019.9.Focus19745

53. Dumke R, Dumke C, Eberle F, et al. Monocentric evaluation of Ki-67 labeling index in combination with a modified RPA score as a prognostic factor for survival in IDH-wildtype glioblastoma patients treated with radiochemotherapy. Strahlentherapie und Onkologie. 2022/10/01 2022;198(10):892–906. doi:10.1007/s00066-022-01959-6

54. Hurvitz SA, Martin M, Press MF, et al. Potent Cell-Cycle Inhibition and Upregulation of Immune Response with Abemaciclib and Anastrozole in neoMONARCH, Phase II Neoadjuvant Study in HR(+)/HER2(-) Breast Cancer. Clin Cancer Res. Feb 1 2020;26(3):566–580. doi:10.1158/1078-0432.CCR-19-1425

55. Sahebjam S, Bazer DA, Rhun RL, et al. A phase 2 study of abemaciclib in patients with brain metastases secondary to non-small cell lung cancer or melanoma. Neurooncol Adv. Jan–Dec 2026;8(1):vdag005. doi:10.1093/noajnl/vdag005

56. Tabatabaei P, Asklund T, Bergström P, Björn E, Johansson M, Bergenheim AT. Intratumoral retrograde microdialysis treatment of high-grade glioma with cisplatin. Acta Neurochir (Wien). Dec 2020;162(12):3043–3053. doi:10.1007/s00701-020-04488-2

57. Lu JF, Bruno R, Eppler S, Novotny W, Lum B, Gaudreault J. Clinical pharmacokinetics of bevacizumab in patients with solid tumors. Cancer chemotherapy and pharmacology. Oct 2008;62(5):779–86. doi:10.1007/s00280-007-0664-8

58. Ostergaard L, Hochberg FH, Rabinov JD, et al. Early changes measured by magnetic resonance imaging in cerebral blood flow, blood volume, and blood-brain barrier permeability following dexamethasone treatment in patients with brain tumors. J Neurosurg. Feb 1999;90(2):300–5. doi:10.3171/jns.1999.90.2.0300

59. Thompson EM, Frenkel EP, Neuwelt EA. The paradoxical effect of bevacizumab in the therapy of malignant gliomas. Neurology. Jan 4 2011;76(1):87–93. doi:10.1212/WNL.0b013e318204a3af

