## Supplemental Table 1 for "Intratumoral microdialysis sampling of abemaciclib in young adults with high-grade glioma": Table S1.docx

**Table S1. Area Under the Curve (AUC) Calculations for Plasma and Brain Dialysate**

|  | Plasma | | | | | Brain Dialysate | | | | | | |
| --- | --- | --- | --- | --- | --- | --- | --- | --- | --- | --- | --- | --- |
|  | K_el_  (1/hr) | adj. Rsq | ^AUC_last_ (hr*nM) | AUC_inf_ (hr*nM) | AUC_inf_ %  Extrapolation | Kel (1/hr) | adj. Rsq | *AUC_last_ (hr*nM) | AUC_0-72h_ (hr*nM) | AUC_0-72h_ % Extrapolation | AUC_inf_ (hr*nM) | AUC_inf_ % Extrapolation |
| Pt 1 | 0.0244 | 0.9817 | 10153.60 | 11947.24 | 15.01 | 0.1798 | 0.9758 | 335.42 | 347.29 | 3.42 | 363.20 | 7.65 |
| Pt 2 | 0.0185 | 0.9982 | 9018.75 | 10930.41 | 17.49 | 0.0127 | 0.4538 | 129.60 | 166.29 | 22.07 | 477.67 | 72.87 |
| Pt 3 | 0.0667 | 0.9476 | 8743.28 | 8940.85 | 2.21 | 0.1881 | 0.6377 | 856.35 | 865.96 | 1.11 | 881.88 | 2.90 |
| Pt 4 | 0.0267 | 0.9961 | 10082.94 | 11704.04 | 13.85 | N/A | N/A | N/A | N/A | N/A | N/A | N/A |

^- An approximate 0-72 hour sampling window following the last dose for each plasma AUC_last_ calculation

*- Times of last quantifiable brain dialysate concentration (T_last_  with respect to last dose) were 25, 43, and 23 hours for Pt 1, 2, and 3, respectively
